# Biogenic amine receptors on the fire ant social chromosome

**DOI:** 10.64898/2026.12.10.772417

**Authors:** Wennan Dai, Zheng Yan

**Affiliations:** State Key Laboratory of Herbage Improvement and Grassland Agro-Ecosystems & College of Ecology, Lanzhou University, Lanzhou, China

**Keywords:** Social supergene, octopamine, tyramine, dopamine, queen discrimination, worker aggression

## Abstract

In the red imported fire ant (*Solenopsis invicta*), alternative haplotypes of a social supergene are associated with colony queen number and worker discrimination among queens. We examined sequence and functional variation in biogenic amine receptors linked to the social chromosome. Four candidate receptors mapped within the inverted region, and a fifth lay just outside an inversion boundary. Three amino-acid variants in octopamine receptor OAMB and tyramine receptor Tyr1 were associated with the *Sb* haplotype and segregated within it. In HEK293T cells, the octopamine concentration eliciting half-maximal calcium signal was 25.7 nM for the *SB* OAMB construct and 204 nM for the *Sb* construct. At dopamine receptor 1 (*DA1*), an *Sb* sequence carried a 718-bp noncoding deletion, and the *Sb* fragment showed lower relative activity in a luciferase reporter assay. In 23 worker–queen encounters, the mean percentage of observations scored as biting or fighting was 6.4% with fluphenazine, 27.5% with 6,7-ADTN, 20.7% with vehicle and 23.7% in untreated controls. The molecular and behavioral observations identify candidate mechanisms through which biogenic amine signaling could affect worker responses to prospective queens.

## Introduction

Octopamine, tyramine, dopamine and serotonin modulate behavior and physiology in insects. Octopamine and tyramine act through their own receptors and can have distinct effects on behavior and metabolism (Roeder, 2005). In the red imported fire ant, *Solenopsis invicta*, expression of several biogenic amine receptors differs between worker task groups (Qi et al., 2018), and queen presence is associated with changes in worker octopamine levels and nestmate discrimination (Vander Meer et al., 2008). Variation in receptor activity or expression could influence which social cues lead to a behavioral response.

Fire ant colonies have either a single reproductive queen (monogyne form) or several (polygyne form). The two forms are associated with alternative haplotypes of a social supergene on chromosome 16, *SB* and *Sb* (Wang et al., 2013; Yan et al., 2020). In polygyne colonies, workers carrying *Sb* can selectively reject queens lacking that haplotype, a classic example of a green-beard effect (Keller and Ross, 1998). Queen cuticular chemistry conveys information about genotype, and chemical signals from *Sb*-carrying workers can also alter how other workers respond to queens (Trible and Ross, 2016; Zeng et al., 2025).

We asked whether receptors near the social supergene differed between *SB* and *Sb*, and whether pharmacological perturbation affected worker behavior toward unfamiliar queens. We compared receptor sequences, examined OAMB and Tyr1 calcium signals and *DA1* reporter activity, and reviewed tissue-specific *DA1* expression. We then quantified worker behavior in a dyadic assay to evaluate whether changes in aminergic signaling could influence escalation during worker–queen encounters.

## Results

### Candidate receptor loci and sequence variation

Octopamine receptor *OAMB* (LOC105199739), tyramine receptor *Tyr1* (LOC105194469), dopamine receptor *DA1* (LOC105206526) and the trace amine-associated receptor 9-like locus *TAAR9* (LOC105193226) mapped within inversion In(16)1. The second dopamine receptor, *DA2* (LOC105205353), mapped just outside the proximal boundary of In(16)3 (Fig. 1). The two *OAMB* reference coding sequences differed at eight single-nucleotide sites, corresponding to five amino-acid substitutions and three synonymous differences. The *Tyr1* coding alignment contained three single-nucleotide differences, including two amino-acid substitutions, and a three-base gap corresponding to a single amino-acid deletion. The two *DA1* reference proteins had identical amino-acid sequences.

**Figure 1.**
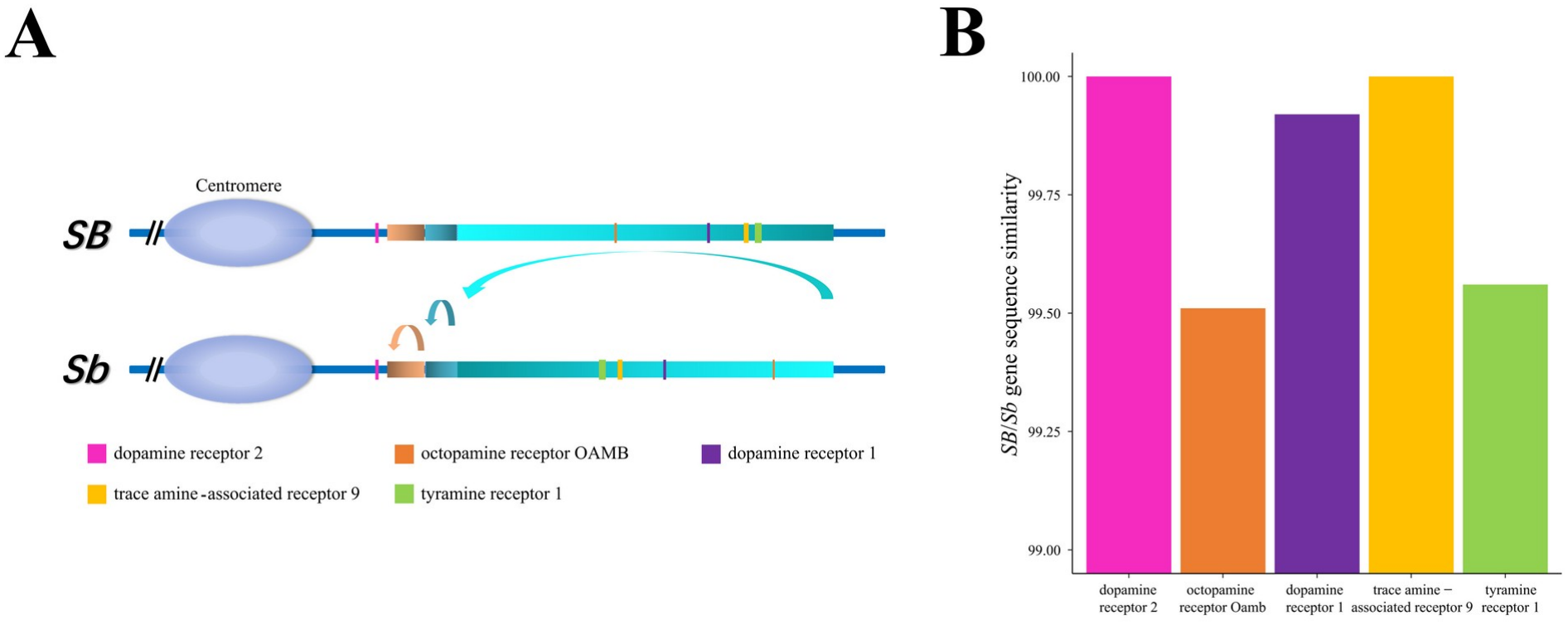
Candidate biogenic amine receptors on the social chromosome. (A) Schematic positions relative to the inversions on the *SB* and *Sb* chromosome 16 haplotypes. (B) Sequence similarity of the compared *SB* and *Sb* reference sequences by locus. The displayed range is 99–100%.

Three amino-acid differences highlighted in the comparative alignments were OAMB P320S and R476L and Tyr1 F127Y (Table 1). All eight hymenopteran comparison sequences shown in the original alignments bore the *S. invicta SB* residue at each of the three sites. In the *Drosophila melanogaster* sequences, the residues corresponding to OAMB 476 and Tyr1 127 matched the *SB* reference. OAMB position 320 instead aligned to glutamine. This comparison is limited to the homologues shown because some receptor annotations differ among taxa. Within fire ants, alternate alleles at all three sites segregated among sampled *Sb* chromosomes of both *S. invicta* and *S. richteri*. The alternate alleles were absent from the sampled *SB* chromosomes in both species.

**Table 1.** Alternate-allele frequencies among sampled *Sb* chromosomes. Coordinates refer to NC_052679.1. The alternate alleles occurred at 0% in the sampled *SB* chromosomes of both species.

| **Receptor** | **Amino-acid change** | **Position** | ***S. invicta*** | ***S. richteri*** |
|---|---|---|---|---|
| OAMB | P320S | 22,952,609 | 94.74% | 31.03% |
| OAMB | R476L | 22,949,512 | 94.74% | 58.62% |
| Tyr1 | F127Y | 19,460,224 | 68.42% | 82.75% |

### OAMB and Tyr1 calcium assays

The two OAMB constructs yielded different concentration–response profiles in HEK293T cells (Fig. 2A). The fitted half-maximal effective concentrations (EC_50_) were 25.7 nM for *SB* and 204 nM for *Sb*, an approximately eightfold difference. The control group also responded to octopamine and showed a lower signal than both OAMB groups at the highest tested concentration. The fits describe apparent potency under the assay conditions.

**Figure 2.**
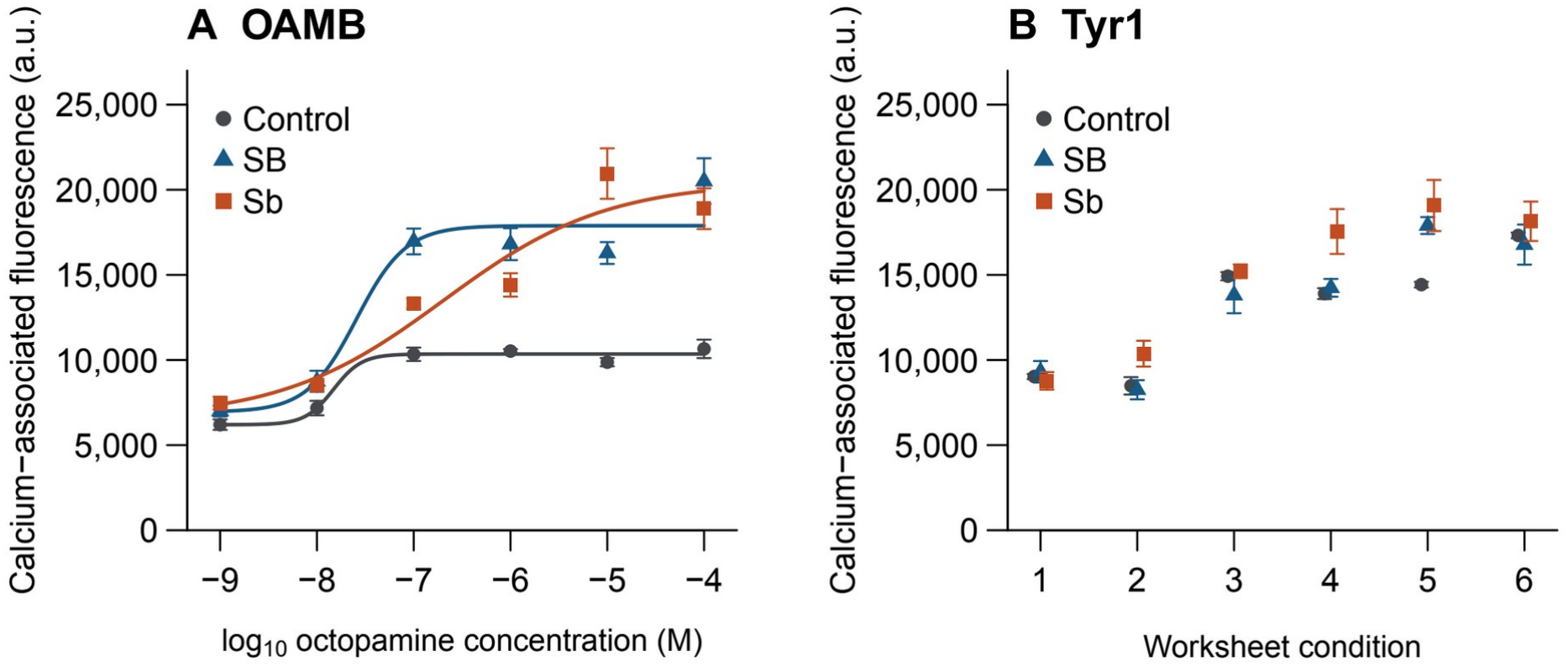
Calcium assays for OAMB and Tyr1. (A) OAMB calcium-associated fluorescence in response to octopamine. Points show mean ± SD of five readings for each construct and four for the control at each concentration. Lines show separate four-parameter logistic fits. (B) Tyr1 screen across six worksheet conditions. Points show mean ± SD of three readings per group. Numerical condition labels are identifiers.

In the Tyr1 screen, the *Sb* construct yielded higher mean signals than the *SB* construct in five of the six recorded worksheet conditions (Fig. 2B). The control signals varied across conditions and exceeded one or both construct means in four of the six conditions. The worksheet labels do not establish concentrations or independent transfections, so the Tyr1 data provide a descriptive comparison.

### DA1 noncoding variation, reporter activity and expression

Alignment of the supplied *S. invicta* sequences showed a 718-base segment present in *SB* and absent in *Sb* between the first two exons in the gene model (Fig. 3A). The aligned gap corresponds to bases 22,746,464–22,747,181 inclusive in the *SB* chromosome 16 reference (NC_052679.1). The aligned flanks also differed at six sites. In the reporter assay, the *Sb* fragment drove lower relative activity than the *SB* fragment, and both produced higher activity than empty vector (Fig. 3B). The reporter results describe the two fragments as a whole.

**Figure 3.**
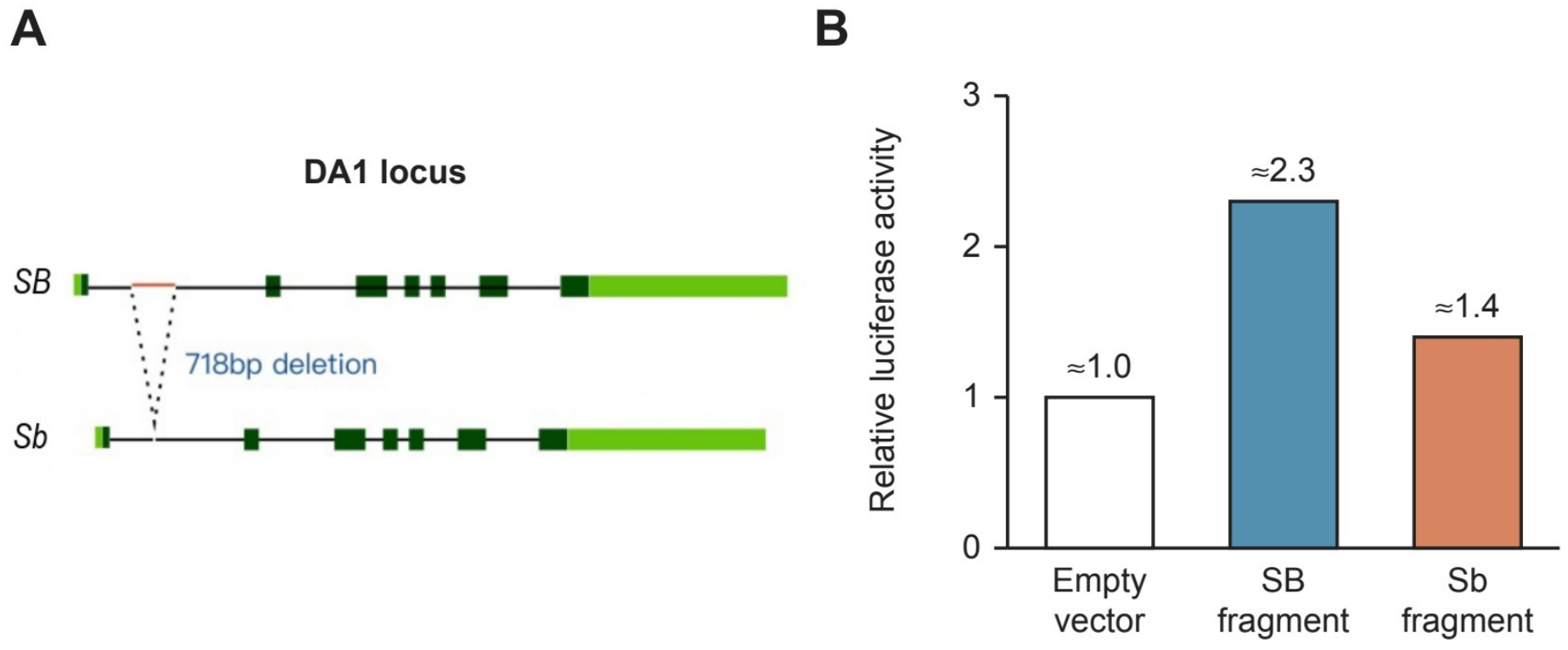
DA1 noncoding variation and relative reporter activity. (A) Gene model showing the interval absent in the *Sb* sequence. (B) Approximate bar heights digitized from the April reporter summary for the empty vector and the *SB* and *Sb* fragments.

Four tissue-level RNA-seq contrasts between *SB/SB* and *SB/Sb* individuals from polygyne colonies yielded positive estimates for *DA1* expression in *SB/SB* relative to *SB/Sb* (Arsenault et al., 2023). The largest difference was 1.01 log_2_ units in worker gasters, with an FDR-adjusted *P* of 0.223. All four comparisons had adjusted *P* values greater than 0.05 (Table 2). A published contrast from the same gyne RNA-seq dataset found lower *DA1* expression in the brains and ovaries of homozygous *Sb/Sb* gynes than in *SB/SB* gynes (Arsenault et al., 2020).

**Table 2.** DA1 expression by tissue in polygyne colonies. Positive log fold changes indicate higher expression in *SB/SB*. FDR-adjusted values are from Arsenault et al. (2023).

| **Tissue** | **Log<sub>2</sub> fold change** | **FDR-adjusted *P*** |
|---|---|---|
| Gyne brain | 0.36 | 0.999 |
| Gyne ovary | 0.14 | 0.921 |
| Worker brain | 0.11 | 1.000 |
| Worker gaster | 1.01 | 0.223 |

### Dopaminergic drugs and worker responses to queens

In 23 scored dyads, the mean share of observations classified as biting or fighting was 6.4% with fluphenazine (*n* = 6), 27.5% with 6,7-ADTN (*n* = 6), 20.7% with dimethylformamide (DMF) vehicle (*n* = 5), and 23.7% in untreated controls (*n* = 6). Relative to vehicle, the mean was 14.3 percentage points lower after fluphenazine and 6.8 points higher after 6,7-ADTN. The observed range was widest in the 6,7-ADTN group (0–71.7%). Fluphenazine-treated encounters also had the largest mean share of observations classified as no interaction (47.8%), compared with 39.0% in the vehicle group (Fig. 4). The comparisons summarize short encounters with one queen genotype.

**Figure 4.**
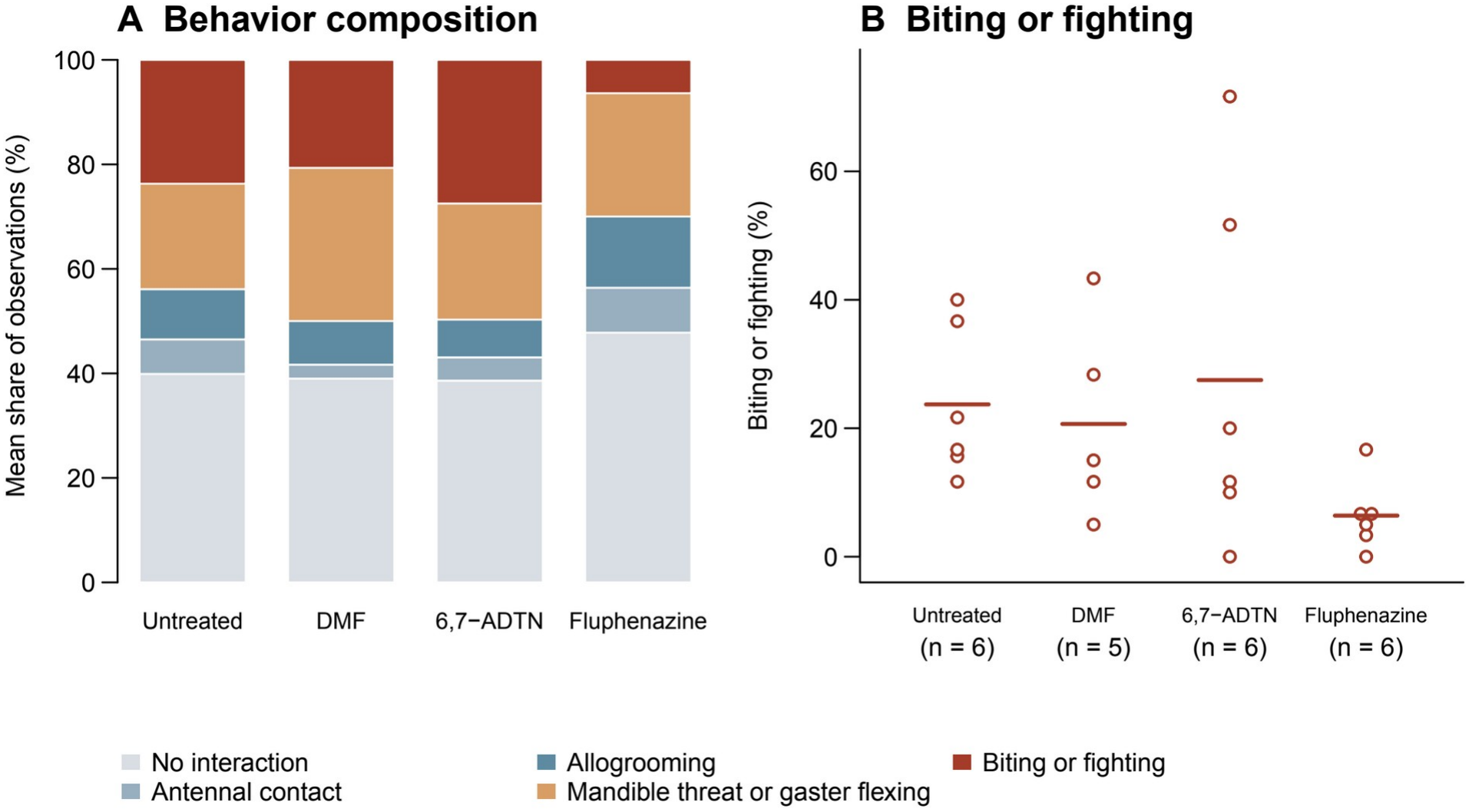
Worker behavior during 10-min encounters with non-nestmate polygyne queens. (A) Mean percentages of observations in each of the five behavior categories. We gave each dyad equal weight. (B) For biting or fighting, each point corresponds to one dyad and horizontal lines show means. Coincident points are offset horizontally. DMF was the solvent vehicle.

In a separate pilot with mixed-genotype worker groups, the documented 24-h observations were survival of both introduced queens in the fluphenazine and untreated examples and survival of one queen in each of the 6,7-ADTN and vehicle examples. Only one photographed example per condition could be traced to these records. The pilot illustrates the group assay and provides no estimate of a treatment effect on survival or queen adoption (Supplementary Fig. S2).

## Discussion

The receptor comparisons identify two sources of functional variation associated with the fire ant social chromosome. The tested *Sb* OAMB construct required a higher octopamine concentration for its half-maximal calcium response. At *DA1*, the two noncoding fragments differed in reporter activity. Inversions and long-range linkage make it difficult to assign a supergene-associated phenotype to a single site, and the shared history of *Sb* among fire ant species complicates extrapolation across species (Yan et al., 2020; Stolle et al., 2022). The frequency results here show that the three focal coding differences segregate within *Sb*.

The calcium readout integrates receptor abundance, coupling efficiency and downstream signaling. Baseline responses in the control group are also relevant to interpreting the difference in apparent OAMB potency. The reference constructs differ at multiple amino acids, so the roles of individual substitutions remain open. The Tyr1 screen illustrates a distinct limitation.

Although the recorded signals varied with the construct and worksheet condition, the missing dose and replicate metadata preclude a comparison of Tyr1 potencies.

The *DA1* reporter contrast is consistent with regulatory differences between the tested *SB* and *Sb* noncoding fragments. The 718-bp difference and substitutions in the flanks are candidate contributors. A comparison of matched constructs and endogenous expression would help identify which variants account for the reporter difference. In the tissue RNA-seq data, genotype and tissue define the interpretation. The comparison involving homozygous *Sb/Sb* gynes addresses a different question from the within-polygyne heterozygote contrasts, and whole-tissue expression estimates do not localize an effect to workers’ relevant sensory circuits.

The dyadic assay suggests that dopaminergic drugs can shift the balance between escalation and other behaviors. The lower mean incidence of biting or fighting after fluphenazine, together with a higher share of observations without interaction, is also consistent with more general changes in activity or arousal. The pharmacology cannot identify the responsible receptor, and the use of a single worker–queen genotype combination limits what the assay says about discrimination.

One hypothesis is that biogenic amine signaling changes the worker response to a given intensity of queen-derived cues. Under a threshold model, individual workers may differ in the cue level at which they change from contact or grooming to attack. A colony-level response would then depend on the distribution of thresholds and on how workers influence one another.

Measurements across graded cue levels, worker genotypes and queen genotypes would distinguish a shift in the cue-dependent response from a general shift in activity. The present experiments did not measure a cue threshold or establish its direction for either haplotype.

## Materials and methods

### Receptor loci and sequence comparisons

We identified receptor loci by RefSeq Gene ID and mapped them relative to the published chromosome 16 inversions (Yan et al., 2020). We compared supplied *SB* and *Sb* coding alignments for *OAMB* and *Tyr1* and projected the selected columns from the existing protein alignments onto the ungapped *SB* residue positions for each gene. We used the annotated coordinates in the pairwise *DA1* sequence alignment and counted consecutive gap columns relative to the *SB* sequence. Genomic coordinates use the *S. invicta* UNIL_Sinv_3.0 *SB* chromosome 16 reference, NC_052679.1. Frequencies are reported as tabulated in the project population summaries, which did not provide per-site sample counts. Supplementary Data 1 provides the focal alignments, residue identities and frequencies.

### Cell-based assays

HEK293T cells expressing *SB* or *Sb* OAMB were assayed at six octopamine concentrations (1 nM–100 µM). We fitted four-parameter logistic curves to the recorded calcium-associated fluorescence separately for each construct and the control, using nonlinear least squares in R. The fits estimated the asymptotes, Hill slope and log_10_ EC_50_ on the recorded signal scale. We summarized five readings per OAMB construct and four for the control at each concentration. For Tyr1, the HEK293T worksheet records three readings per group in each of six conditions. We report mean and standard deviation on the worksheet scale. Run identifiers were unavailable for the readings, precluding an estimate of variation among independent experiments.

The *SB*- and *Sb*-derived *DA1* noncoding fragments were placed upstream of the promoter in pGL3-Promoter. Relative luciferase activity for each insert was compared descriptively with the empty-vector group. We digitized the three bar heights from the April summary by calibrating against the zero and three axis marks. The replicate-level measurements and definition of the plotted error bars were unavailable.

### Transcriptomic contrasts

We extracted the processed *DA1* (SINVBB1_12927) expression contrasts for *SB/SB* and *SB/Sb* individuals from polygyne colonies from output associated with Arsenault et al. (2023). We retained the study’s log_2_ fold changes and genome-wide false-discovery-rate-adjusted *P* values. We cite the published *SB/SB* versus *Sb/Sb* gyne contrast separately (Arsenault et al., 2020). Worker and gyne RNA-seq reads are available through GEO accessions GSE205680 and GSE149726, respectively.

### Behavioral assays

Source colony records identify Guangzhou, China, as the collection area. Colonies were classified by the number of reproductive queens, with social form checked using a PCR assay targeting inversion breakpoints in pooled worker DNA. A dyad comprised an *SB/SB* monogyne worker and a non-nestmate *SB/Sb* polygyne queen. We applied a 0.4-µL aliquot of 6,7-ADTN hydrobromide or fluphenazine dihydrochloride in DMF to the worker’s head. Vehicle controls received DMF alone and untreated controls received no topical application. Workers rested for about 1 h and acclimated to the arena before the queen was introduced. We recorded behavior for 10 min.

Observations were assigned to five categories (Supplementary Fig. S1). These were no interaction, antennal contact, allogrooming, mandible threat or gaster flexing, and biting or fighting. We divided each count by the total number of observations recorded for that dyad and averaged these proportions across dyads within treatment. Twenty-two dyads had 60 scores, and one untreated dyad had 64. We used the recorded totals as denominators. Colony identifiers were unavailable for individual trials. We summarize at the dyad level and make no inference about colony-level treatment effects.

The design record for the mixed-group pilot describes a group of 300 monogyne workers and 100 polygyne workers. The polygyne workers received the specified treatment before the groups were combined. Two non-nestmate polygyne queens were introduced, and the photographed outcomes correspond to the 24-h observation. Outcomes from the displayed groups are given as examples.

## Data and code availability

Supplementary Data 1 contains the source values for the calcium and behavioral analyses, the variant, reporter and expression summaries, the focal alignments, and R analysis code. The public transcriptomic reads are available through NCBI GEO (GSE205680 and GSE149726). The scoring photographs and pilot examples are included in the supplementary figures.

