## Supplementary material for "Biogenic amine receptors on the fire ant social chromosome": analysis.R

```
# Run from the directory containing the supplementary CSV files.
# Base R is sufficient. Figure 2 and Figure 4 use these quantities.
calcium <- read.csv("OAMB_calcium.csv")
calcium$construct_or_control <- factor(calcium$construct_or_control,
                                       levels = c("Control", "SB", "Sb"))
fit_curve <- function(group) {
  measurements <- subset(calcium, construct_or_control == group)
  names(measurements)[3:4] <- c("x", "response")
  nls(response ~ bottom + (top - bottom) / (1 + 10^((logEC50 - x) * hill)),
      data = measurements,
      start = list(bottom = 6000, top = 19000, logEC50 = -7.2, hill = 1.2))
}
calcium_fits <- setNames(lapply(levels(calcium$construct_or_control), fit_curve),
                         levels(calcium$construct_or_control))
ec50 <- vapply(calcium_fits, function(fit) 10^coef(fit)[["logEC50"]], numeric(1))
print(ec50)
cat("Sb to SB EC50 ratio:", ec50[["Sb"]] / ec50[["SB"]], "\n")
calcium_summary <- aggregate(calcium_assay_signal ~ construct_or_control + log10_octopamine_M,
                             data = calcium, FUN = function(x) c(mean = mean(x), sd = sd(x)))
print(calcium_summary)

dyads <- read.csv("Dyadic_behaviour.csv")
stopifnot(all(rowSums(dyads[paste0("level_", 0:4)]) == dyads$total_scored))
dyads$bite_fight_percent <- 100 * dyads$level_4 / dyads$total_scored
dyad_groups <- split(dyads$bite_fight_percent, dyads$treatment)
print(t(vapply(dyad_groups,
               function(x) c(n = length(x), mean = mean(x), median = median(x),
                             min = min(x), max = max(x)), numeric(5))))

levels_of_behaviour <- paste0("level_", 0:4)
behaviour_percent <- dyads[levels_of_behaviour] / dyads$total_scored * 100
behaviour_summary <- aggregate(behaviour_percent, list(treatment = dyads$treatment), mean)
print(behaviour_summary)

tyramine <- read.csv("Tyr1_calcium_screen.csv")
tyramine_summary <- aggregate(calcium_assay_signal ~ construct_or_control + worksheet_condition,
                              data = tyramine, FUN = function(x) c(mean = mean(x), sd = sd(x)))
print(tyramine_summary)
```
