## Supplementary material for "Biogenic amine receptors on the fire ant social chromosome": README.txt

Supplementary Data 1
Biogenic amine receptors on the fire ant social chromosome
Wennan Dai and Zheng Yan

OAMB_calcium.csv contains the recorded signals for Figure 2A. WT in the
dose-response worksheet is designated SB in the source figure. Each group
contains four control or five receptor rows per concentration. Columns
report log10 octopamine concentrations in mol/L as shown in the source
figure. Repeated row identifiers describe worksheet structure and do not
establish independent transfections.

Tyr1_calcium_screen.csv contains the group-labeled values in the HEK293T
worksheet Tyr1_293T_overexpress_Calcium_230731_5.xlsx. The six numeric
condition labels index the six observed columns because the worksheet
gives no independently verified dose map. WT is designated SB. The
points in Figure 2B use mean and SD across the three readings in each
group and column. Horizontal offsets improve readability.

Dyadic_behaviour.csv preserves the five category counts for all 23 worker–
queen encounters in the 12 January 2023 ADTN summary. Level 0 is no
interaction, level 1 antennal contact, level 2 allogrooming, level 3
mandible threat or gaster flexing, and level 4 biting or fighting. Dyad
numbers distinguish rows within treatment. Each treatment mean is an
unweighted mean over its recorded dyads. One untreated dyad has 64
scores. The other 22 have 60.

Variant_frequencies.csv contains the reported alternate-allele frequencies
in the S. invicta and S. richteri samples. Coordinates are from NC_052679.1
and amino-acid positions from the supplied S. invicta SB references.
The source frequency summary contains no per-site sample counts.

Selected_homologue_residues.csv reports residues for taxa shown in the
April summary's comparative alignments. Protein accession numbers and
original annotation labels are given for the comparison sequences.
Receptor labels vary across species. Residues were read from the alignment
columns corresponding to the stated ungapped S. invicta SB positions.

OAMB_reference_CDS_alignment.fasta and Tyr1_reference_CDS_alignment.fasta
are the supplied pairwise coding alignments. DA1_reference_interval_alignment.fasta
is the supplied noncoding alignment. Its SB interval begins at 22,746,262
on NC_052679.1, and its Sb interval refers to CM021191.1. The 718-base
gap starts at offset 202 from the first aligned SB base, yielding positions
22,746,464–22,747,181 inclusive. The sequence records document this
reference comparison and do not identify the endpoints of the reporter
inserts.

DA1_expression.csv contains the processed SB/SB versus SB/Sb comparisons
within polygyne colonies for DA1 (LOC105206526, SINVBB1_12927) from the data
associated with Arsenault et al. (2023), doi:10.1111/mec.16830. RNA-seq reads
are available at NCBI GEO GSE205680 (workers) and GSE149726 (gynes).

DA1_reporter_summary.csv contains approximate values digitized from the
April summary's reporter figure. The plotted zero and three marks were
used as calibration references. These records are summary values.

analysis.R uses base R to reproduce the OAMB fits and summaries of both
calcium assays and the dyadic scores. After extracting the archive, run
Rscript analysis.R from the directory containing the CSV files.
